# Scalable Replication-Based Activity Mapping of T Cell Receptor-Peptide-MHC Libraries

**DOI:** 10.64898/2026.12.28.777193

**Authors:** Blythe Irwin, Robert Novak, Jean Choi, Jenna Corbin, Cody Martin, Alison Huang, Zixuan Liu, Anurag Mishra, Michael E. Birnbaum, Bruce D. Walker, Brandon J. DeKosky

**Author notes:** Correspondence (B.J.D.). Equal contribution (Blythe Irwin, Robert Novak).

## Abstract

T cell receptors (TCRs) provide specific recognition of peptide:major histocompatibility complex (pMHC) antigens presented by cognate antigen-presenting cells. However, available technologies cannot screen activating TCRs from immune repertoires against panels of disease-relevant pMHC antigens presented in an activating cell:cell mammalian context. To accelerate detection of functional TCR:pMHC interactions, here we introduce the Replication-based Protein Ligand Cellular Activation (RePLiCA) assay to accelerate the analysis of functional cell:cell TCR:pMHC interactions.

## Main Text

T cell receptors (TCRs) bind to peptide antigens presented on highly polymorphic major histocompatibility complex (pMHC) with specificity and sensitivity, while also maintaining sufficient cross-reactivity to recognize the vast sequence space of pMHC antigens^1–3^. Functional TCR identification is critical for basic understanding of immune function due to their central role in adaptive immunity, including for targeted vaccine design and for TCR-based therapeutics^4,5^. However, the tremendous scale of possible TCR:pMHC interactions (10^15^-10^21^ by some estimates^2,6,7^) presents modern biotechnologists with an enormous scientific and technical challenge.

A variety of high-throughput screening systems have been developed to accelerate understanding of TCR:pMHC engagement (**Table S1**). A critical consideration for TCR:pMHC screening is that TCRs often have low affinity (micromolar) to their cognate antigens, and also that TCR activation propensity is not directly correlated with TCR:pMHC binding affinity^8,9^. Avidity-based ‘one-vs.-many’ screens are commonly performed with either a defined TCR- or a defined pMHC-multimer, where a tetramer or other multimer provides enhanced avidity to stabilize the bound state^10^. ‘One-vs.-many’ avidity screens have been effectively used to deorphanize a single TCR against a library of pMHCs^11–13^, and also to identify the cognate TCRs for a single defined pMHC antigen using multimer technologies. ‘One-vs.-many’ screens can also use TCR activation-based systems^14–16^. TCR:pMHC ‘library-vs.-library’ technologies provide higher scale but substantially more complexity. Avidity-based staining of T cells with barcoded pMHC multimers provided a major boost with large-scale TCR:pMHC data for the field^17^, although these binding-only screens lack information on activation and may struggle to capture low-affinity but highly activating TCR:pMHC pairs. Affinity-based yeast display methods have also been reported^18^. In an exciting advance, lentiviral entry-based methods have also been used to deconvolute TCR and pMHC^19,20^, although these systems do not replicate the TCR:pMHC in a native mammalian cell:cell context. Fluorescence-activated droplet sorting (FADS) has been reported to deconvolute matched pairs at lower throughput while also providing functional readouts^21^. However, FADS relies on droplet-based microfluidics and is subject to Poisson statistical limitations to achieve dual cell compartmentalization, which severely limits accessibility and experimental throughput. TCR:pMHC screening technologies with enhanced simplicity and scale that also preserve mammalian cell:cell signaling will accelerate understanding of TCRs and accelerate therapeutic development.

To address these important gaps, here we introduce the Replication-based Protein:Ligand Cellular Activation assay (RePLiCA) (**Fig. 1**). RePLiCA enables massively parallel TCR:pMHC analysis via large-scale combinatorial library screening and activating pair resolution by next-generation sequencing (NGS), using standard lab equipment without microfluidics. In the present implementation, TCR:pMHC libraries expressing both TCR and pMHC genes from a single amplicon are transduced into engineered mammalian T cell lines lacking endogenous MHC expression (**Fig. 1B**). A doxycycline-inducible TRE3G promoter controls a bicistronic single-chain trimer pMHC and mCherry reporter, while a separate SV40 constitutive promoter bicistronically expresses TCRβ and TCRα. TCR:pMHC libraries are passaged in bulk in the absence of doxycycline and also in the presence of dasatinib, preventing undesired cellular activation during bulk culture. Then, dasatinib is removed, doxycycline is added to induce pMHC expression, and cells encoding TCR:pMHC libraries are seeded within a biocompatible 3-dimensional collagen hydrogel. Each T cell is physically isolated from other members of the library within the dense hydrogel culture, with initial seeding at ∼1 million cells/mL (supporting ∼70 million TCR:pMHC-encoding seeded cells per T-225). Over 2-3 days of in-gel expansion, TCR:pMHC-encoding cells replicate into clonal descendant colonies where adjacent daughter cells that encode the same TCR:pMHC may interact (**Fig. 1A**). Replicated colonies expressing functional TCR:pMHC will activate, present surface CD69, and express genes under control of NFAT, the latter of which can be detected with fluorescent reporters (e.g., NFAT-GFP). Facile collagenase gel digestion enables single-cell recovery and sorting into activated and non-activated populations via MACS or FACS, while the integrated TCR:pMHC transgenes enable bulk recovery and subsequent rounds of activation screening. Finally, TCR:pMHC gDNA libraries are extracted from desired screening rounds, PCR-amplified, and sequenced via NGS for quantitative determination of activating vs. non-activating TCR:pMHC pairs.

**Figure 1.**
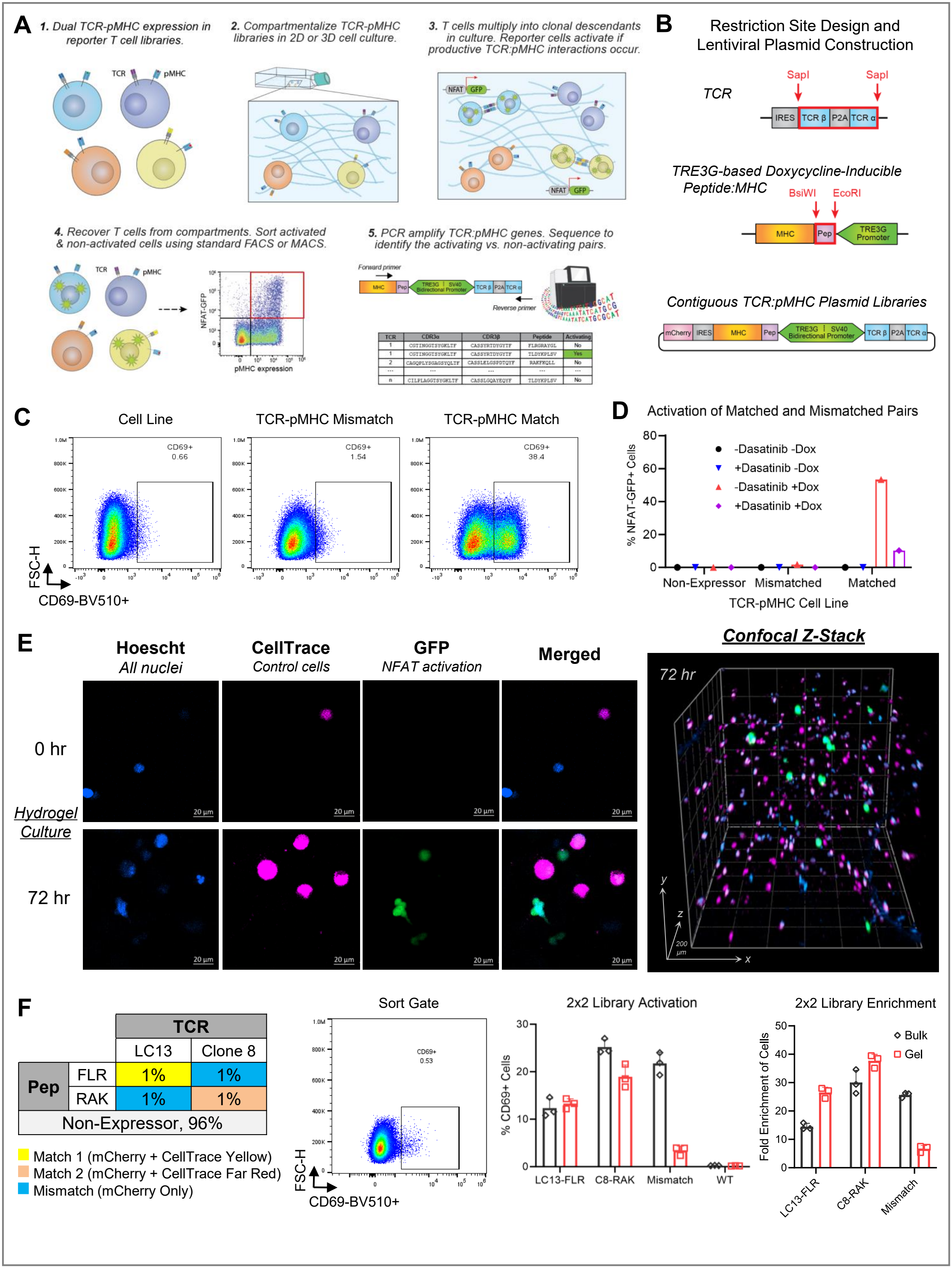
RePLiCA provides a scalable platform that supports cell-cell activation based screening of TCR:pMHC pairs. **(A)** In the RePLiCA system, each cell within a cellular library expresses a TCR:pMHC pair. Single cells from the library are cultured within physically constrained hydrogels and replicate, enabling TCR:pMHC interactions between adjacent clonal descendants. Subsequent sorting and high-throughput DNA sequencing is used to identify functional pairs. **(B)** Vector for concurrent expression of TCR and doxycycline-inducible pMHC from a single plasmid, along with restriction sites for combinatorial TCR and pMHC library cloning. **(C)** Flow cytometry analysis of cell lines from bulk well plate culture assays. Cells expressing control known activating TCR:pMHC pairs showed higher CD69 surface presentation compared to non-activating controls and to the untransduced reporter cell line. **(D)** Bulk well plate assays with known activating TCR:pMHC pairs revealed that activation was dependent on inclusion of 1 μg/mL doxycycline. 50 nM dasatinib could also be used to suppress cell activation while in culture. Data show n=1 sample per group. **(E)** Confocal microscopy was used to visualize in-gel expansion and activation of known pairs during mixed 3D culture with CellTrace-stained non-activating clones at a 1:10 ratio. Microscopy demonstrated that expansion and GFP+ cell activation occurred over 72 hours in hydrogel culture, and that GFP+ activation was absent from control CellTrace+ non-activating clones despite their close proximity to activated colonies (in some cases <20 µm after 72 hr.) A confocal microscopy z-stack visualized the 3-dimensional distribution; arrow length denotes 200 µm for each dimension. **(F)** A synthetic 2×2 library of matched and mismatched TCR:pMHC pairs were sorted and analyzed using the RePLiCA system (Gel) or in well plate culture (Bulk). CellTrace dyes were used to track activation across matched vs. mismatched clones within the library. CD69 surface protein presentation revealed that the RePLiCA system enriched for known positive pairs effectively compared to the mismatched control cell lines. Data show n=3 replicates.

Initial tests of the plasmid system in well plates using both SKW-3 and Jurkat-CD8 β2-microglobulin knockout cell lines showed efficient activation by flow cytometry only with appropriately matched TCR:pMHC (Matched: Clone 8^13^-RAKFKQLL, Mismatched pair: TM9-RAKFKQLL, **Fig. 1C, Fig. S1**). Titrations of dasatinib and doxycycline demonstrated effective kinetic control of activation and induction for the engineered TCR:pMHC cells, enabling bulk library culture without widespread cross-clonal activation, with confirmed activation using a panel of nine HLA-B*08:01-restricted TCRs (**Fig. 1D, Figs. S2-S3**). Cellular replication and appropriate activation of matched TCR:pMHC pairs within hydrogel cell clusters were then verified via confocal microscopy with the Jurkat-CD8 β2-microglobulin knockout cell line further encoding NFAT-GFP (**Fig. 1E**). Laser-scanning confocal microscopy demonstrated that cell clusters began as single cells and then reliably expanded within gels over 72 hours. Negative control non-activating reporter cells remained reliably GFP-, notwithstanding their very close proximity (10-20 µm) to nearby activating GFP+ positive control colonies (**Fig. 1E**).

We next screened a defined 2×2 synthetic TCR:pMHC library to further quantify in-hydrogel performance. We generated cell lines of two known TCRs (LC13^22^ and Clone 8^13^) with their known cognate pMHCs (HLA-B*08:01-FLRGRAYGL and HLA-B*08:01-RAKFKQLL, respectively). Activating pairs were labeled with CellTrace Yellow (LC13-FLR) or CellTrace Far Red (C8-RAK) to quantitatively track activation in the mixed library setting, with each TCR:pMHC clone added at a prevalence of 1% into a background of 96% non-transduced Jurkat reporter cells (**Fig. 1F, Fig. S4**). We compared library performance in bulk culture (where all cells can interact with others) vs. in collagen hydrogels where the replicated descendant cell colonies were physically isolated from other colonies within the library. We found that CD69 expression in appropriately matched pairs was comparable to bulk controls (13% and 19%, respectively), with strong enrichment for matched TCR:pMHCs in the gel setting (mean of 26-fold and 38-fold, respectively, across n=3 replicates). As expected, mismatched TCR:pMHC cells were highly activated in a bulk setting due to cross-interactions with other TCR:pMHC cells in the mixed library, but showed low activation in physically constrained hydrogel culture. Similarly, mismatched cell enrichment was suppressed in gels compared to the bulk controls (**Fig. 1F**). These 2×2 synthetic library data demonstrated RePLiCA’s capacity to leverage hydrogel-based cell expansion and flow cytometry to purify matched TCR:pMHC pairs from mismatched negative controls.

Next we applied the RePLiCA assay to analyze mammalian cell:cell activation features of previously reported TCR:pMHC pairs deposited in the VDJdb data repository^23^. We first mined the database for every HLA-A*02:01-restricted TCR reported against HIV-1-derived pMHCs (140 TCRs and 25 peptides, 3,500 combinations), and also for every TCR reported against HLA-A*02:01 pMHC from the five most-represented genes in the database associated with Type 1 Diabetes (T1D) (ZNT8, INS, IGRP, PTPRN, and GAD65; 162 TCRs and 47 peptides, 7,614 combinations). These HIV-1 and T1D datasets each contained one well-documented TCR that has been extensively characterized both for its activation potential and TCR:pMHC co-crystal structure (the 868 TCR against the p17 Gag-derived SL9 epitope family of HIV^24–26^, and the 1E6 TCR against an insulin-derived epitope^27–31^). At the same time, the mined datasets predominantly consisted of TCR:pMHC pairs mined from pMHC multimer assays, which recent reports confirmed often do not stimulate TCR activation when evaluated in a mammalian cell:cell context^32^. Thus, our libraries contained known controls for consistency checks, while also constituting a rich source to annotate new cell:cell TCR:pMHC activation pairs in epitopes of high relevance for HIV-1 protection and T1D autoimmunity.

TCR:pMHC libraries were generated in a streamlined two-step process of TCR synthesis using TCRAFT^20^, followed by combinatorial peptide cloning into the designed TCR:pMHC lentiviral vector (**Fig. 2A, 2E, Fig. S5, Table S2**). Transduced HIV-1 and T1D cell libraries were bulk sorted for mCherry expression, then each generated cell library was analyzed for single-cell clonal activation in triplicate. Three rounds of hydrogel-based RePLiCA screening and activation-based sorting enriched the NFAT-GFP+ activating TCR:pMHC cells from initial reactivity of ∼5% to a plateau of ∼70% in HIV-1 and ∼40% in T1D (**Fig. 2B, 2F, Fig. S6, Table S3**).

**Figure 2.**
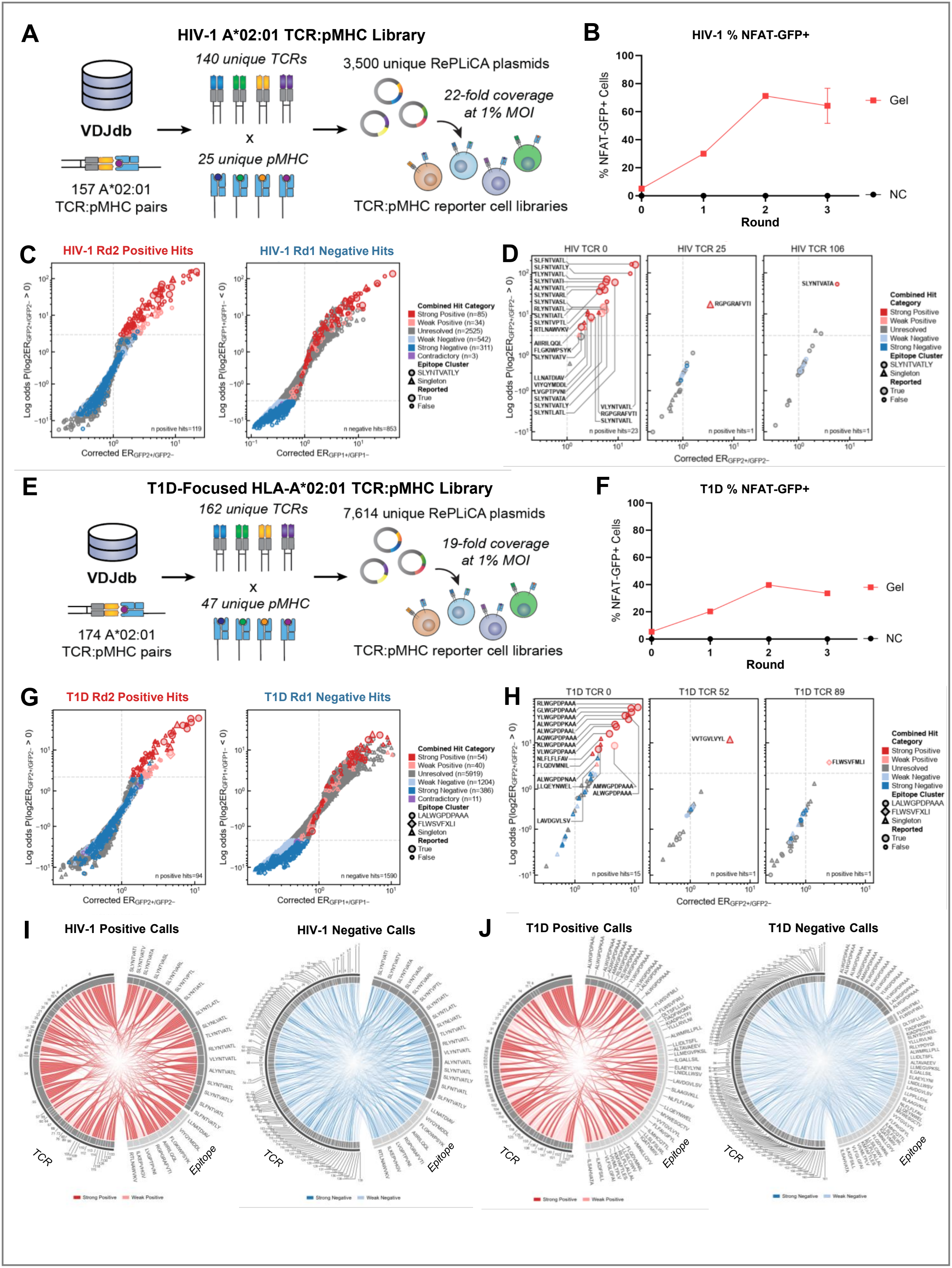
Analysis of diverse combinatorial TCR:pMHC libraries comprised of TCRs and pMHC antigens relevant to HIV-1 and type 1 diabetes (T1D). **(A)** Data mining and cell line library generation workflow for an HLA-A*02:01-restricted HIV-1 focused TCR:pMHC variant library. All matching HLA-A*02:01 pMHCs from HIV-1 and their associated TCRs were mined from the VDJdb. All 3,500 combinations thereof were cloned and transduced into mammalian cells for RePLiCA screening. **(B)** Fraction of NFAT-GFP+ cells within the HIV-1 TCR:pMHC library after recovery from hydrogels across three rounds of RePLiCA screening. Experiments were performed in triplicate, error bars show ± standard deviation for all rounds. NC-negative control cell line lacking transduced TCR:pMHC. **(C)** *Left* Positive hits for HIV-1 were defined as TCR:pMHC pairs with greater than 0.95 probability of having a corrected ER_Rd2_GFP+/Rd2_GFP-_>0. TCR:pMHC pairs with less than 0.95 probability are not necessarily negative hits; coloring from independent negative hitcalling is included for comparison. *Right* Negative hits for HIV-1 were defined as TCR:pMHC pairs with greater than a 0.95 probability of having a corrected ER_Rd1_GFP+/Rd1_GFP-_<0. TCR:pMHC pairs with less than 0.95 probability are not necessarily positive hits; coloring from independent positive hitcalling is included for comparison. **(D)** Representative HIV-1 library positive hitcalls, including the previously reported HIV-1 TCR clone 868 (TCR 0) targeting a p17 Gag-derived epitope. **(E)** Data mining and cell line library generation workflow for an HLA-A*02:01-restricted T1D focused TCR:pMHC variant library. All matching HLA-A*02:01 pMHCs from five highly represented T1D-associated genes (ZNT8, INS, IGRP, PTPRN, and GAD65) and their associated TCRs were mined from the VDJdb. All 7,614 combinations thereof were cloned and transduced into mammalian cells for RePLiCA screening. **(F)** Fraction of NFAT-GFP+ cells within the T1D TCR:pMHC library after recovery from hydrogels across three rounds of RePLiCA screening. Experiments were performed in triplicate, error bars show ± standard deviation for all rounds. NC-negative control cell line lacking transduced TCR:pMHC. **(G)** *Left* Positive hits for T1D were defined as TCR:pMHC pairs with greater than a 0.90 probability of having a corrected ER_Rd2_GFP+/Rd2_GFP-_>0. TCR:pMHC pairs with less than 0.90 probability are not necessarily negative hits; coloring from independent negative hitcalling is included for comparison. *Right* Negative hits for T1D were defined as TCR:pMHC pairs with greater than 0.90 probability of having a corrected ER_Rd1_GFP+/Rd1_GFP-_<0. TCR:pMHC pairs with less than 0.90 probability are not necessarily positive hits; coloring from independent positive hitcalling is included for comparison. **(H)** Representative T1D library positive hitcalls, including the previously reported T1D TCR clone 1E6 (TCR 0) targeting an insulin-derived epitope. **(I)** Circos plot illustrating all positive TCR:pMHC interactions (left) and negative interactions (right) for the HIV-1 TCR:pMHC library. **(J)** Circos plot illustrating all positive TCR:pMHC interactions (left) and negative interactions (right) for the T1D TCR:pMHC library.

In the HIV-1 library, all previously validated activating epitopes for TCR clone 868 were faithfully replicated within our activation data (SLYNTVATL, SLFNTVATL, SLYNTVARL, TLYNTVATL, VLYNTVATL, SLYNTLATL, SLYNTVATI, ALYNTVATL, SLYNTVATV, SLYNTVPTL, SYLNTVASL, SLYNTVATA, RLYNTVATL, SLYNTIATL, **Fig. 2D**, denoted as HIV-1 TCR0). Similarly for the T1D library, all eleven previously reported activation pairs in VDJdb for TCR clone 1E6 were observed by RePLiCA (ALWGPDPAAA, YLGPDPAAA, ALWGPDPAAL, ALGWPDPDKAA, GLWGPDPDAAA, VLWGPDPAAA, AQWQPDPAAA, AQGWPDPDAAA, KLWGPDPDAAA, ALWGPDPDNAA, RLWGPDPAAA, AMWGPDPAAA, **Fig. 2H**, denoted as T1D TCR0)^27^. Some lower-level noise (presumably from lentiviral dual integration) was observed, and signal noise was minimal relative to the high-potency interacting pairs. Calibrating our data based on the known positive control TCRs, we established a bioinformatic pipeline incorporating Bayesian inference from a binomial count distribution model to determine confident positive and negative hits (see **Methods**). HIV-1 and T1D library entropy reduced over screening rounds while data converged across replicates, with the bulk of convergence evident by Round 2, consistent with the assay effectively purifying true interacting pairs (**Fig. S7**). A broader analysis of the HIV-1 and T1D data revealed a total of 119 and 94 confident positives, and 853 and 1,590 confident negatives, respectively (**Fig. 2C, D, G, H, I, J**), with many of these matching prior pMHC multimer binding assay results (**Fig. 2D, H**). Given the 5-12% positive call rate among resolved pairs, we presume that most remaining pairings were non-activating but lacked confident activity assignments due to low prevalence in Round1_GFP- and Round1_GFP+ sort data across all replicates. These 2,656 confident assignments represent the most diverse set of TCR:pMHC cell:cell activation-based pairings reported by a single study to date and will serve as a valuable community resource, including for TCR:pMHC prediction assays and for model training with high-confidence positive and negative pairs.

Here we show that RePLiCA provides a platform for screening diverse TCR and pMHC libraries based on functional activation in a cell:cell context. RePLiCA’s modular cloning pipeline integrates seamlessly with other high-throughput library generation techniques, including TCRAFT^20^ and emulsion-based TCRα:β gene assembly^33,34^, and supports TCR library generation from single-cell NGS data and from large patient repertoires respectively. In-hydrogel clonal expansion enables 1:1 clonal encounters without fragile doublet sorting, Poisson limitations, or combinatorial cell:cell encounter-probability decay. We demonstrated library sizes of up to 10^4^ interacting pairs with >10-fold coverage screened in triplicate assays, and library sizes approaching 1 million unique TCR:pMHC pairs are feasible with the presented lentiviral transduction techniques and multi-round positive and negative activation-based screening. Future implementations will utilize recombinase-mediated cassette exchange to eliminate lentiviral assay noise and increase library sizes. Simple and cost-effective collagen hydrogel encapsulation along with small molecule inducers & inhibitors provides synchronization and temporal assay control. Rapid gel solidification (<1 hour) and a high cell seeding density (∼1 million cells/mL) enables screening in dense culture formats, with scalable readouts of both positive and negative interaction pairs by bulk NGS. Overall, RePLiCA provides a feasible approach to more comprehensively map TCR:pMHC activity in a mammalian cell:cell context and can be readily extended to other cell:cell protein:ligand interaction systems with integrated cellular reporter pathways. Important immediate applications of RePLiCA include TCR:pMHC database generation & validation, active learning campaigns with machine learning models (including synthetic TCR design campaigns), and general TCR-based therapeutic discovery.

## Materials and Methods

### Jurkat Cell Line Engineering

We engineered an internally established Jurkat J76 T cell line, devoid of TCR alpha and beta chains, expressing CD8 and a green fluorescent protein (GFP) reporter under nuclear factor of activated T cells (NFAT) control, similar to a previously reported strain encoding NFAT-CFP^20^. Cells were lentivirally transduced (using a pLVX backbone) to express reverse tetracycline-controlled transactivator (rtTA) protein carrying a geneticin resistance marker. Stable cells were selected with geneticin (Thermo Fisher) at 2.5 mg/mL for 7 days and maintained in culture with geneticin at 1 mg/mL. Beta-2-microglobulin (*B2M*) and Fas receptor proteins were disrupted using CRISPR/Cas9-mediated gene disruption using nucleofection. sgRNA for *B2M* and *FLR* were designed using the Knockout Design Tool (Synthego, Redwood City, California), with target sequences (5’ to 3’): *B2M*, GGCCACGGAGCGAGACAUCU; *FLR*, UUGGAAGGCCUGCAUCAUGA.

Engineered Jurkat cells were resuspended in the Cell Line Solution and Supplement 1 mix from the SE Cell Line 4D X Kit S (Cat# V4XC-1032, Lonza, Basel, Switzerland,). Cas9 was diluted in dPBS to a final concentration of 6 µM and sgRNAs were diluted in nuclease-free water to a final concentration of 40 µM. Each sgRNA was incubated with Cas9 at a 1:1 ratio for 20 minutes at room temperature. 500,000 cells resuspended in 20 µL were mixed with 3 µL of each sgRNA:Cas9 ribonucleoprotein complex and 0.25 uL of Alt-R Cas9 Electroporation Enhancer (Cat# 1075916, Integrated DNA Technologies, Coralville, Iowa), then were electroporated in 16-well cuvette strips using the CL-120 program. 75 µL of pre-warmed complete medium (RPMI (Cytiva, Marlborough, MA) supplemented with 10% FBS, 1% pen/strep, and 1% non-essential amino acids (Thermo Scientific)) was added to cells and incubated for 10 minutes at room temperature. The cell suspension was transferred to 125 µL of pre-warmed complete medium in a 96-well plate. Cells were incubated at 37 °C, 5% CO_2_ for 48 hours before being moved to larger volumes for bulk culture.

Single cell clones were established and selected after editing based on low background expression of the reporter, strong upregulation of GFP upon stimulation with phorbol 12-myristate 12-acetate (PMA, 100 ng/mL, Millipore Sigma, Burlington, MA) and ionomycin (1 µg/mL, Sigma-Aldrich, St. Louis, MO), and low expression of TCR, HLA-A,B,C, and Fas receptor assessed by flow cytometry and sequencing. The following monoclonal antibodies were used to assess surface expression: TCRab-AF700 (IP26, Biolegend, San Diego, CA), HLA-A,B,C-APC (W6/32, Biolegend), and CD95-PerCP/Cy5.5 (DX2, Biolegend). Flow cytometry analysis was performed using the MA900 flow cytometer (Sony Biotechnology, San Jose, CA). Genomic DNA was isolated from selected clones using the Quick-DNA Miniprep Kit (Cat# D3024, Zymo, Irvine, CA). The selected clone is henceforth referred to as TCR^-^-B2M^-^-FAS^-^ NFAT-GFP^+^ Jurkats. Cells tested negative for mycoplasma using the Mycoplasma PCR Detection Kit (Cat# ab289834, Abcam, Cambridge, United Kingdom).

### Controlled Activation and Suppression of Defined TCR:pMHC Activation Pairs

Plasmids expressing doxycycline-inducible single-chain trimer pMHC were designed on Snapgene and synthesized in a lentiviral pLVX backbone by GenScript (Piscataway, NJ). Plasmids were maxiprepped and transfected into HEK cells using Lipofectamine 3000 alongside lentiviral packaging (psPAX2 Addgene #12260) and envelope (pMD2.G Addgene #12259) plasmids. HEK cells were washed after 24 hours, and viral supernatant was harvested after 48 hours. Lentivirus was filtered using a 0.45 µm pore syringe filter (CELLTREAT, Ayer, MA) and added to SKW-3 cell lines constitutively expressing either matched and mismatched TCRs^33,34^ and mCherry alongside 8 µg/mL polybrene and cultured for 24 hours. Transduced cells were washed with complete media (10% FBS, 1% Pen/Strep, 1% Glutamine, 1% NEAA, in RPMI 1640) with +/-1 µg/mL doxycycline and cultured for an additional 2 days to induce pMHC transgene expression. Cells were stained for TCR (anti-TCRab AF700, Cat. #306730, BioLegend, San Diego, CA) and pMHC (anti-G4S AF405, Cat. #38907L, Cell Signaling Technology, Danvers, MA) expression and viability (Live/dead Near-IR, Cat. #L34975, Thermo Fisher Scientific, Waltham, MA) and sorted via FACS for dual TCR and pMHC expression.

Sorted cell lines were expanded for at least one week without doxycycline, then cultured for 2 days with 1 µg/mL doxycycline to induce pMHC expression. Cells were stained for TCR (anti-TCRab AF700, Cat. #306730, BioLegend, San Diego, CA), pMHC (anti-G4S AF405, Cat. #38907L, Cell Signaling Technology, Danvers, MA), and CD69 expression (anti-CD69 BV510, Cat. #310936, BioLegend, San Diego, CA), washed, and measured via flow cytometry to determine activation of matched and mismatched cells.

For imaging experiments, LC13-FLR dual expressing Jurkat cells were mixed at a 1:10 ratio with non-expressor Jurkat cells and stained with CellTrace Far Red. Cells were seeded into bulk well and gel 8 well microscopy slides (Cat. #83813, Ibidi, Fitchburg, WI) at 72, 48, 24 and 0 hour timepoints with 1 µg/mL doxycycline. Before imaging, cells were stained at 1:1000 with Hoechst live cell stain and washed three times with PBS. Cells were imaged on a fully automated ZEISS Celldiscoverer 7 confocal imaging microscope including 3D scanning with a motorized XYZ drive. Imaging was performed with a Plan-Apochromat 5x/0.35 objective lens and an LSM 900 unit with Airyscan 2 SuperResolution mode. The optical section thickness for 2D images was ∼15 µm. For 3D imaging, z-stacks were acquired with 80 optical sections at 10 µm intervals over a range of 795 µm, along with Airyscan processing to enhance resolution. Analysis was performed using ZEISS ZEN lite 3.15 software.

### TCR:pMHC Data Mining and Library Generation

TCR and pMHC interaction data were mined from the VDJdb, exported from the vdjdb.com webpage on September 4^th^, 2025. Unique paired TCRs were exported as TRAV, TRAJ, TRBV, TRBJ genes and CDR3α and CDR3β amino acid sequences. The TCRAFT package (https://github.com/birnbaumlab/TCRAFT) was then used to generate CDR3 oligos based on the exported TRAV, TRAJ, TRBV, TRBJ genes and CDR3α and CDR3β amino acid sequence data. CDR3 oligos were ordered from IDT (Coralville, Iowa). Amino acid sequences were codon optimized for expression in human cells, and we appended a 5’ (AGCCTGGCCCTGGTGACGAATTCC) and 3’ (GGTGGAGGAGGTTCTGGAGGTGGTGGTAGTGGTGGTGGTGGATCGATCCAGCGTACGCCAAAG) flanking sequence for cloning into the RePLiCA vector. Peptide epitope oligos were also ordered from IDT.

TCR CDR3 and peptide oligo pools were amplified with KAPA HiFi HotStart DNA polymerase (Sigma-Aldrich) with a minimal possible cycle number (10-12 cycles) to minimize library bias. Oligo pools were gel-extracted to ensure the correct band size and column purified. The bidirectional TCR:pMHC pLVX lentiviral plasmid backbone with HLA-A*02:01 was prepared for cloning by digesting twice with EcoRI and BsiWI restriction enzymes along with rSAP (NEB, Ipswich, MA) for 4 hours at 37 °C, followed by a 20 minute heat activation at 80 °C to reduce background. Vector DNA gel extracted and column purified. Peptide oligo pools were also digested with EcoRI and BsiWI, without rSAP, gel extracted and column purified. Plasmid backbones and peptide oligo insert DNA were mixed at a 1:3 molar ratio and ligated for 16 hours at 16 °C using T4 DNA ligase (NEB, Ipswich, MA). Ligation product was cleaned and concentrated, then transformed into MegaX *E. coli* (Cat. #C640003, Thermo Fisher Scientific, Waltham, MA). Transformed cells were spread onto agar plates under carbenicillin resistance (Teknova, Hollister, CA), and diluted to determine colony number. Plates were incubated for 24 hours at 30 °C and cells were maxiprepped. Dilution plates were counted to confirm >1,000-fold library coverage. Peptide plasmid libraries were maxiprepped and stored at -20 °C for later cloning.

TCR CDR3 oligo libraries were cloned into complete TCRs using TCRAFT^20^. CDR3 oligo libraries were mixed with TRBV-TRAC vector pools 1A and 1B and ligated via golden gate reaction with BbsI (NEB, Ipswich, MA). Ligation products were dialyzed and transformed into MegaX *E. coli*. Transformed cells were spread onto agar plates under chloramphenicol resistance (Sigma-Aldrich, Burlington, MA) and diluted to determine colony number. Plates were incubated for 24 hours at 30 °C and cells were maxiprepped. Dilution plates were counted to confirm >1,000-fold library coverage. Plasmid libraries were maxiprepped, pooled, then split and mixed with TRBC-P2A-TRAV vector pools 2A and 2B. Complete TCRs were assembled via Golden Gate reaction with BsmBI and BsaI (NEB, Ipswich, MA) for pools 2A and 2B, respectively. Ligation products were dialyzed and transformed into MegaX *E. coli*. Transformed cells were spread onto agar plates under chloramphenicol resistance and diluted to determine colony number. Plates were incubated for 24 hours at 30 °C and cells were maxiprepped. Dilution plates were counted to confirm >1,000-fold library coverage. TCR plasmid libraries were maxiprepped, pooled, and stored at -20 °C for later cloning steps.

To insert generated TCRAFT TCR libraries into the prepared peptide-MHC library backbones, peptide plasmid libraries were digested twice with SapI and rSAP (NEB, Ipswich, MA) for 4 hours at 37 °C, followed by a 20-minute heat activation at 80 °C to ensure minimal background. TCR plasmid libraries were digested once with SapI. Digested peptide backbone and TCR insert libraries were gel extracted and purified. Peptide backbone and TCR insert DNA were mixed at a 1:3 molar ratio and ligated for 16 hours at 16 °C. Ligation product was cleaned and concentrated, then transformed into MegaX *E. coli*. Transformed cells were spread onto agar plates under carbenicillin resistance and diluted for colony counting. Plates were incubated for 24 hours at 30 °C and cells were maxiprepped. Dilution plates were counted to confirm >100-fold library coverage. Generated TCR:pMHC vector libraries were maxiprepped and stored at -20 °C.

TCR:pMHC plasmid vector libraries were transfected into HEK cells via Lipofectamine 3000. Cells were washed after 24 hours, and viral supernatant was harvested over 48 hours and filtered using a 0.45 µm pore syringe filter (CELLTREAT, Ayer, MA). Lentivirus was concentrated by incubating overnight with Lenti X concentrator at 4 °C, pelleting via centrifugation at 1,500×*g* for 45 min at 4 °C, resuspending in 6 mL RPMI. Lentiviral libraries were stored at -80 °C until use.

Lentiviral particles were added to TCR-B2M-Fas- NFAT-GFP+ Jurkat cells alongside 8 µg/mL polybrene and cultured for 24 hours. Transduced cells were washed with fresh complete media with 1 µg/mL doxycycline and 50 nM dasatinib and cultured for an additional two days to induce pMHC transgene expression without activation. Lentiviral transduction MOI was kept at approximately 1% to maximize single transgene integration.

After 2 days of doxycycline induction, transduced cells were washed twice and stained for pMHC expression (anti-G4S PE, Cat. #38907L, Cell Signaling Technology, Danvers, MA) for 30 min at 4 °C. Cells were washed twice and incubated with anti-PE magnetic microbeads (Miltenyi, Gaithersburg, Maryland) for 20 min at 4 °C. Cells were washed twice and filtered, then passed through MACS LS columns (Miltenyi). Flowthrough was discarded, and positively selected cells were plunged, washed twice, and filtered. FACS was performed on mCherry+ reporting cells. Total cell yield was at least 19-fold library size for complete library coverage. Libraries were passaged without doxycycline and in the presence of 50 nM dasatinib to prevent activation of mispaired clones in bulk culture.

### Activation-based Screening of TCR:pMHC Libraries

For the 2×2 synthetic library screens, the highly activating pairs TCR pairs LC13-FLRGRAYGL (LC13-FLR) and Clone 8-RAKFKQLL (C8-RAK) were stained with CellTrace Yellow and CellTrace Far Red respectively. Matched CellTrace stained lines, and unstained mismatched counterparts LC13-RAK and C8-FLR, all expressed mCherry constitutive reporters and were mixed at a 1:1:1:1:96 ratio with SKW-3 wildtype cells. Single cells were encapsulated in 0.2% w/v collagen gels (Cat. #354249, Corning, Corning, NY) in complete media (10% FBS, 1% Pen/Strep, 1% Glutamine, 1% NEAA, in RPMI 1640) at a density of 1e6 cells/mL with complete media +1 µg/mL doxycycline added at 1x gel volume over the gels and incubated for 48 hours. Gels were digested using Collagenase I for 30-60 minutes at 37°C (Cat. #17100017, Thermo Fisher Scientific, Waltham, MA), releasing cells for cellular reporter analyses via flow cytometry. Matched controls comparing hydrogel cultures to bulk well-plate culture demonstrated minimal impacts of the hydrogel on growth and cell population recovery after digest. Cells were stained for viability (Live/dead Near-IR, Cat. #L34975, Thermo Fisher Scientific, Waltham, MA), and CD69 expression (anti-CD69 BV510, Cat. #310936, BioLegend, San Diego, CA), and fluorescence was measured on a Sony MA-900 flow cytometer. The percentage of activation and fold enrichment of cells in CD69+ gate was quantified via FlowJo analysis. Enrichment per group was calculated as the fraction of each CellTrace-identified clone in the CD69+ gate divided by its corresponding fraction in the live gate To screen HIV-1 and T1D TCR:pMHC libraries, a total of 2 million cells were incubated in triplicate (6 million total cells per library) in collagen hydrogels for 48 hours along with 1 µg/mL doxycycline and sorted for NFAT-GFP+ activation. Post-sort, cells were expanded and activation was suppressed via the addition of 50 nM dasatinib. Activated GFP+ cells were seeded in hydrogels again for two additional rounds of sorting, for a total of three rounds of screening in triplicate for each of the two libraries.

### Genomic DNA Extraction

Genomic DNA (gDNA) was extracted from 2 million frozen pelleted cells per condition using Monarch® Spin gDNA Extraction Kit (NEB, Ipswich, MA), according to the manufacturer’s recommendations. Briefly, frozen cell pellets were thawed on ice and resuspended in 100 µL 1x DPBS, then incubated for 5 minutes at 56 °C treated with Proteinase K, RNase A, and Cell Lysis Buffer (Cat. #T3010L, NEB, Ipswich, MA). Lysed samples were thoroughly mixed with 400 µL gDNA Binding Buffer then transferred to a Monarch Spin Column S2C inserted into a collection tube and centrifuged for 1 minute at 18,000×*g*. Columns were washed twice using 500 µL gDNA Wash Buffer with centrifugation for 1 minute at 18,000×*g*. For elution, columns were incubated for 5 minutes at room temperature in 100 µL gDNA Elution Buffer preheated to 60 °C, then centrifuged for 1 minute at 18,000×*g*. Extracted gDNA concentration was estimated with a NanoDrop OneC spectrophotometer (Thermo Fisher Scientific, Waltham, MA). gDNA extracts were stored at -20 °C until PCR amplification.

### Paired TCR:pMHC Amplicon PCR for NGS Preparation

Amplification was performed in 50 µL reaction volumes consisting of 25 µL master mix, 2.5uL 10uM forward primer, 2.5uL 10uM reverse primer, 500 ng template gDNA, and nuclease-free water to a final volume of 50 µL using Q5 High-Fidelity 2X Master Mix (New England Biolabs). Two PCR primers were designed to yield a TCR:pMHC sequence with an amplicon size of approximately 2,400 bp (*for*: CTTTGGCGTACGCTGGATC; *rev*: GCAGACAGACTTGTCACTGG). 2.5 µg gDNA template was used for the for HIV-1 library, and 5 µg was used for the T1D library. A T100 Thermal Cycler (Bio-Rad, Hercules, CA) was used under the following conditions: 30 seconds at 98 °C for initial denaturation, followed by 25 cycles of 10 seconds at 98 °C for denaturation, 67 °C for annealing, 30 seconds/kb at 77 °C for extension, and a final extension for 2 minutes at 77 °C. Amplification products were cleaned and concentrated using a DNA Clean & Concentrator kits (Zymo Research, Irvine, CA) prior to gel electrophoresis. Electrophoresis of PCR products was conducted at 100V for 60 minutes in 1% UltraPure™ Low Melting Point Agarose (Invitrogen, Thermo Fisher Scientific) in 1x TAE buffer, with SYBR™ Safe DNA Gel Stain (Invitrogen, Thermo Fisher Scientific) added to the gel prior to casting. The bands corresponding to paired TCR:pMHC sequences were visualized and excised from the gel, then purified using Zymoclean™ Gel DNA Recovery kit (Zymo) according to the manufacturer’s recommendations.

### Bioinformatic Analysis

Amplicons were sequenced using Oxford Nanopore Technologies PromethION 2 long read sequencing platform (Oxford, United Kingdom). Analysis was performed on the MIT Engaging cluster. Reads were quality filtered using the chopper package (https://github.com/wdecoster/chopper/)^35^ with minimum length 1,000 and a minimum average Phred score of 5 to eliminate the very lowest quality reads. For each library, two blastdb were then created containing unique CDR3α and unique CDR3β nucleotide sequences. Each read was mapped to a TCR based on the best CDR3α and CDR3β match output by BLAST with word size 13, evalue 1, reward 3, gap open 5, and gap extend 5 parameters, and the highest bitscoring match with an evalue < 1 was used as the CDR3 match. Reads with CDR3 sequences from two different TCRs were discarded.

Because the short peptide epitope is located between defined, invariant sequences, we opted for a faster approach using the regex package in python. Forward and reverse complement versions of the 5’ and 3’ flanking regions were searched for using a fuzzy regex search with a maximum of 4 and 7 substitutions allowed, respectively. For each read where flanking regions were found, the internal nucleotide sequence was compared to a database of all non-clashing single and double nucleotide substitution mutants of peptide epitope sequences contained in the library. Epitope amino acid sequences were clustered with IEDB’s Next Generation Tools using the cluster-break method with a percent identity of 0.7^36^.

For all downstream analyses, we converted read counts to effective cell counts based on the frequency within a given population and the number of sorted and founder cells:

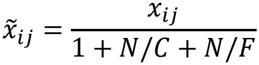

where *x_ij_* is the number of reads assigned to the pair of TCR *i* and peptide *j*, *N* is the total number of reads in the population of interest, *C* is the number of sorted cells into the population, and *F* is the number of founder cells for the population from the previous round.

### Statistical Assignments of Positive and Negative TCR:pMHC Interactions

We implemented a system to account for the accumulated evidence in both positive- and negative-interaction sorted samples across rounds of activation-based screening. These screens incorporate multi-round replicate sequencing data to detect confident positive and confident negative TCR:pMHC interaction pairs in a dataset. Positive interactions were called from quantitative comparisons of Round2_GFP+ vs. Round2_GFP- sorted NGS data. Negative interactions were called from quantitative comparisons of Round1_GFP- vs. Round1_GFP+ sorted NGS data.

To estimate the probability of a TCR:pMHC pair resulting in activation within a single comparison, we used enrichment between GFP+ vs. GFP- sorted populations as a proxy. To account for uncertainty across counts, we modeled the GFP+ effective counts 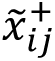 conditioned on the total effective cell counts across both sorting gates 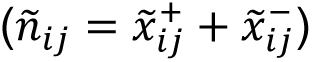 as samples drawn from a beta-binomial distribution:

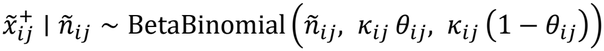

Here, *κ_ij_* is the beta-binomial concentration (large values indicate less overdispersion across replicates) estimated from TCR:pMHC pairs that were well-measured across replicates in a two-step process for global overdispersion across all pairs and within-replicate dispersion for a single pair. *θ_ij_* is the probability of a cell containing the *i*, *j* TCR:pMHC pair sorting into the GFP+ gate. We then estimated the posterior distribution over the enrichment with a t-distributed prior on the enrichment centered at 0 and parameters fit by a maximum likelihood Empirical Bayes algorithm with numerical integration over a grid.

We then decomposed the observed library-relative enrichment for a given pair *s_ij_* into 4 terms to isolate the enrichment specific to the pairing of TCR *i* and peptide *j* and not from an increased baseline of either, such as a TCR that binds MHC irrespective of the peptide or a peptide that strongly expresses:

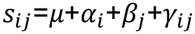

Here *α_i_* is the baseline of TCR *i*, *β_j_* is the baseline of peptide *j*, *μ* is an absorbing term to account for the overall library enrichment and is roughly equal to the GFP+/GFP- sorting ratio, and *γ_ij_* is the enrichment that is specific to the pairing of TCR *i* and peptide *j*. We refer to *γ_ij_* as the “corrected ER”. *μ*, *α_i_*, and *β_j_* were jointly estimated using an iterative median polish method for two-way models.

For each replicate, the binomial log-likelihood over *γ_ij_* was summed, followed by addition of the prior’s log probability, to get a single posterior distribution over *γ_ij_* that was used to score all pairs. We performed a sweep of various corrected ER and logit thresholds, and selected the cutoffs for each library where lowering the cutoffs would greatly increase the number of called hits. By this approach, we retained pairs whose posterior probability for *γ_ij_* > 0 exceeded 0.95 for the HIV-1 library or 0.9 for the T1D library for both positive and negative calls.

### Assessing Replicate Support of Interaction Assignments

After independently calling positive and negative hits from the Round 2 and Round 1 comparisons, respectively, we quantitatively categorized each call into 4 categories (strong, weak, replicates contradict, and unresolved) with a weighted vote from each informative replicate, where the weights were the posterior probabilities from each replicate. The vote criteria required 3 informative replicates to have an average posterior probability of ∼0.75, or 2 informative replicates with an average posterior probability of ∼0.875. Weak hits had a weighted vote > 0 for positive hits and < 0 for negative hits, meaning that there was no net disagreement among replicates. Replicate contradictory hits had a weighted vote in the opposite direction of the pooled call. Unresolved hits did not meet the posterior probability threshold.

Once hits were categorized across independently called positive and negative hits, pairs called in either campaign were summarized into a single label. A pair was labeled a strong positive if its Round 2 positive call was strong, and its Round 1 negative call was not strong. Likewise, a strong negative was indicated if the Round 1 negative call was strong and its Round 2 positive call was not strong. Pairs with a weak call in one round, and either no call or a contradictory call in the other, were labeled weak positive or weak negative. Pairs with strong calls in opposite directions in both rounds, or whose only calls were contradicted by their own replicates, were labeled contradictory. Pairs with weak calls in opposite directions in both rounds, or with no call in either round, were labeled unresolved. A strong call in one round thus took precedence over a weak or contradictory call in the other. As expected, the assignments of positive and negative interactions were highly mutually exclusive (i.e., only 3 positive hits from Round 2 were also called as negative hits in Round 1 from the HIV-1 library, and only 11 contradictory hits from the T1D library), indicating an ability to effectively separate functional performance data into positive and negative interaction bins.

## Data Availability Statement

Raw sequencing data deposited in the NCBI Short Read Archive will be available by the time of publication. All custom code used to analyze the data and generate figures will be made available at the DeKosky laboratory Github page at the time of publication. Additional data can be obtained from the corresponding author on reasonable request.

## Acknowledgements

We thank Caroline Herndon for assistance with figure preparation, and Yolanda Diao, Forest White, Wilfredo Garcia-Beltran, Sarah Sobol, and Michael Detamore for helpful discussions and guidance. We thank Stuart Levine for support with NGS sequencing, Michael Waring, Nathalie Bonheur, and Kat Folz-Donahue for assistance with flow cytometry, and Ramiro Massol for assistance with microscopy experiments.

## Funding

This work was also supported by NIH grants R01AI190177, R21AI178021, by the National Science Foundation, The American Cancer Society, and the Koch Institute for Integrative Cancer Research. This work was also delivered as part of the MATCHMAKERS team, supported by the Cancer Grand Challenges partnership financed by CRUK (CGCATF-2023/100009), the National Cancer Institute (OT2CA297514), and The Mark Foundation for Cancer Research. C.M. acknowledges funding support as a Novo Nordisk Fellow in the MIT-Novo Nordisk Artificial Intelligence Postdoctoral Fellows Program. Experiments were performed at the Imaging Core Facility of the Ragon Institute of MGH, MIT and Harvard, which is a part of the Harvard Center for AIDS Research (CFAR), an NIH funded program (P30AI060354). The content is solely the responsibility of the authors and does not necessarily represent the official views of the National Institutes of Health nor the Ragon Institute.

## Author Contributions

Designed experiments: B.I., R.N., J.C.C., J.N.C., A.M., M.E.B., B.W., B.J.D. Performed experiments: B.I., R.N., J.C.C., J.N.C., A.H., Z.L., A.M. Analyzed the data: B.I., R.N., J.C.C., C.M., B.J.D. Writing: B.I., R.N., B.J.D. Reviewing and editing: all authors

## Competing Interests

The authors have filed a U.S. provisional patent application describing the technology introduced here.

## Supplementary Figure Legends

**Figure S1.**
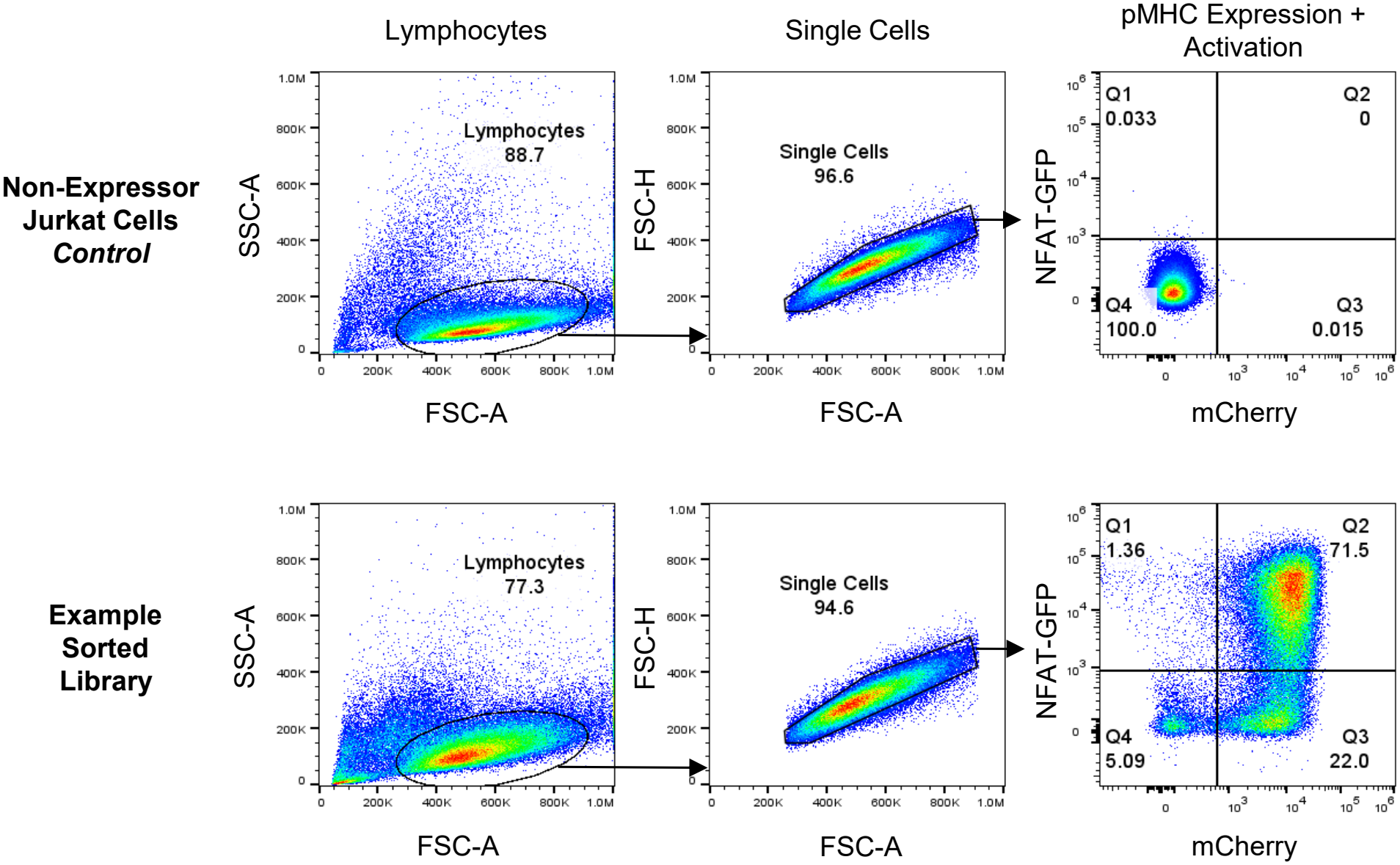
Flow cytometry gates used to sort and analyze reporter cell activation within TCR:pMHC libraries. Cells were first gated for lymphocyte size (FSC-A vs SSC-A) followed by single cells (FSC-A vs FSC-H). Cells were then gated for mCherry fluorescence, the expression reporter, and also for NFAT-GFP as a marker of TCR:pMHC activation. Cells were sorted into mCherry+GFP+ (Q2) and mCherry+NFAT-GFP-(Q3) groups.

**Figure S2.**
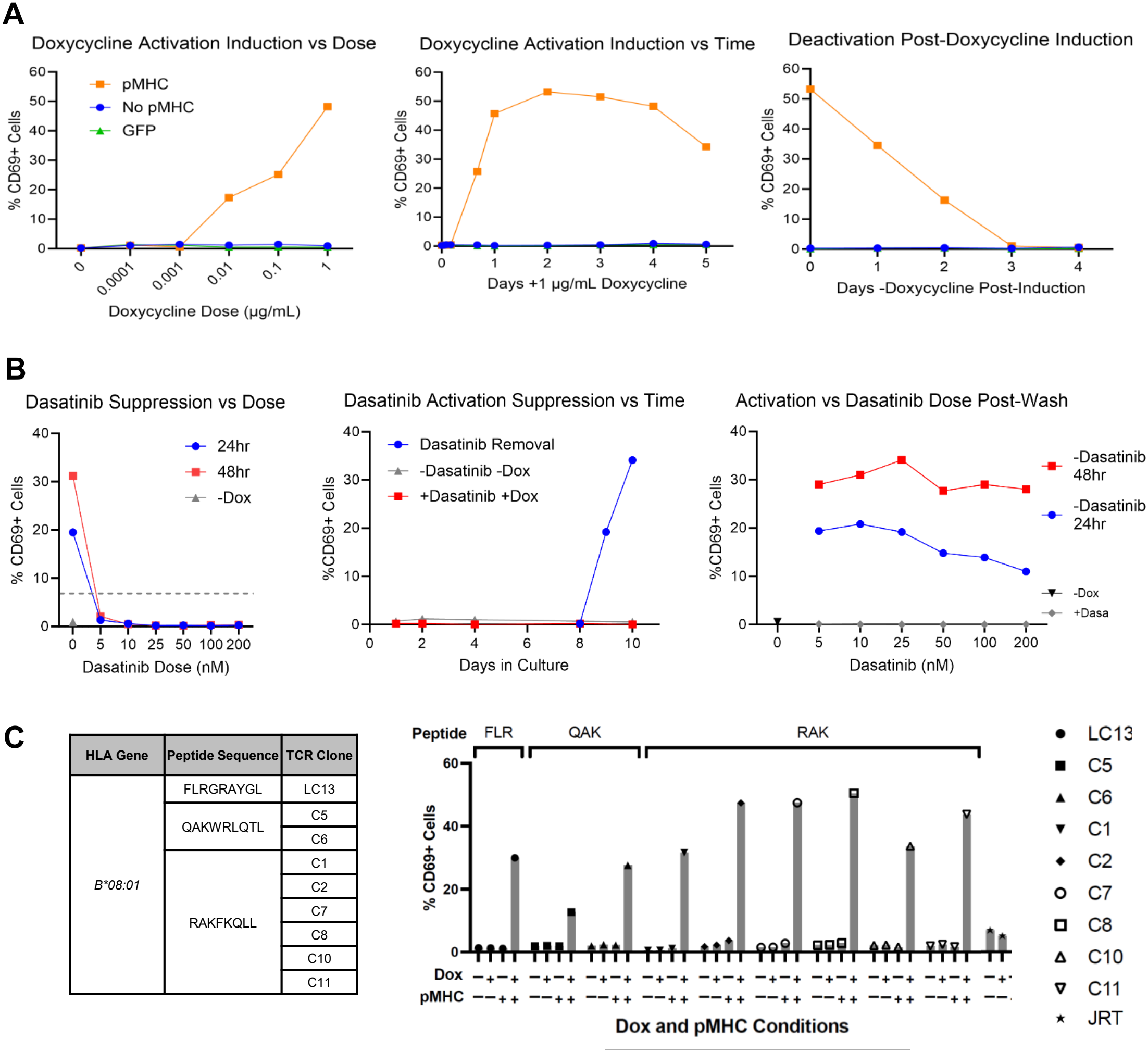
Tunable control of TCR activation using doxycycline-based pMHC induction and dasatinib-based suppression of TCR signal transduction. **(A)** Activation kinetics (% CD69+ cells) in monoclonal SKW-3 cells with constitutive LC13 TCR expression. Doxycycline dosage in bulk culture was varied over a period of days, and LC13 TCR cells with doxycycline-inducible matched FLR pMHC (“pMHC”) were compared to the same LC13 TCR cells expressing a lentiviral doxycycline-inducible GFP control (“GFP”), and to LC13 TCR cells lacking any doxycycline-inducible gene expression (“No pMHC”). Data show n=1 sample per group. **(B)** Kinetics of SKW-3 cell activation (% CD69+ cells) under dasatinib suppression over various dasatinib dosages and days +/-dasatinib for monoclonal TCR:pMHC (LC13-FLR) cells in bulk culture. The LC13 TCR was under constitutive expression, and the FLR pMHC was doxycycline inducible. Data show n=1 sample per group. **(C)** Validation of appropriate activation in well plates for SKW-3 cell lines with constitutively expressed TCRs restricted to HLA-B*08:01, and in the presence or absence of lentivirally transduced doxycycline-inducible matched pMHC. Data show n=1 sample per group.

**Figure S3.**
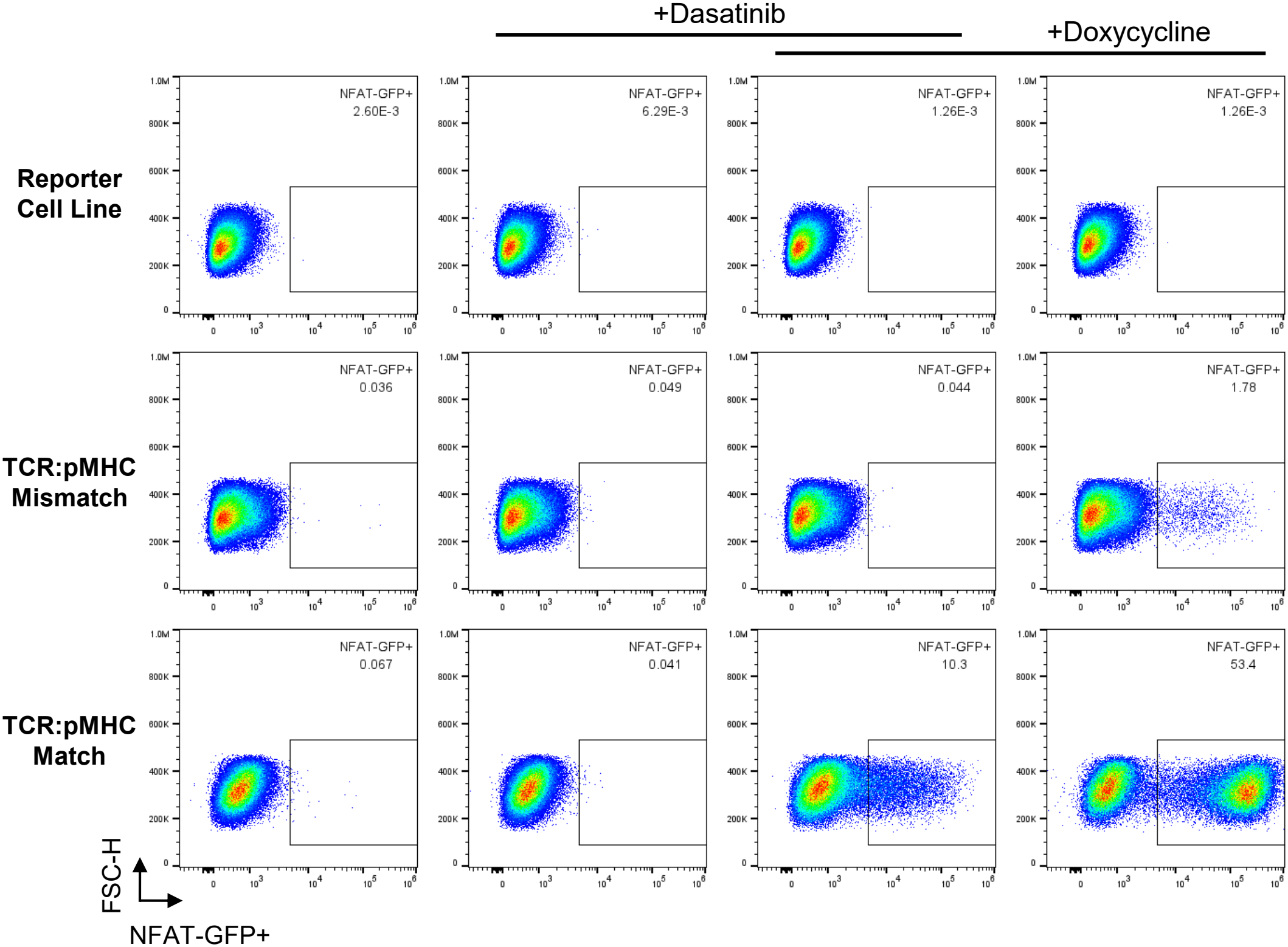
Activation of matched and mismatched TCR:pMHC pairs under doxycycline induction and dasatinib suppression conditions. Flow cytometry plots revealed a higher NFAT-GFP expression in bulk well plate assays with known TCR:pMHC pairs compared to non-activating pairs and cell line controls. Conditions used +/- 1 μg/mL doxycycline and +/- 50 nM dasatinib. Values correspond to the graphical display in Fig. 1D.

**Figure S4.**
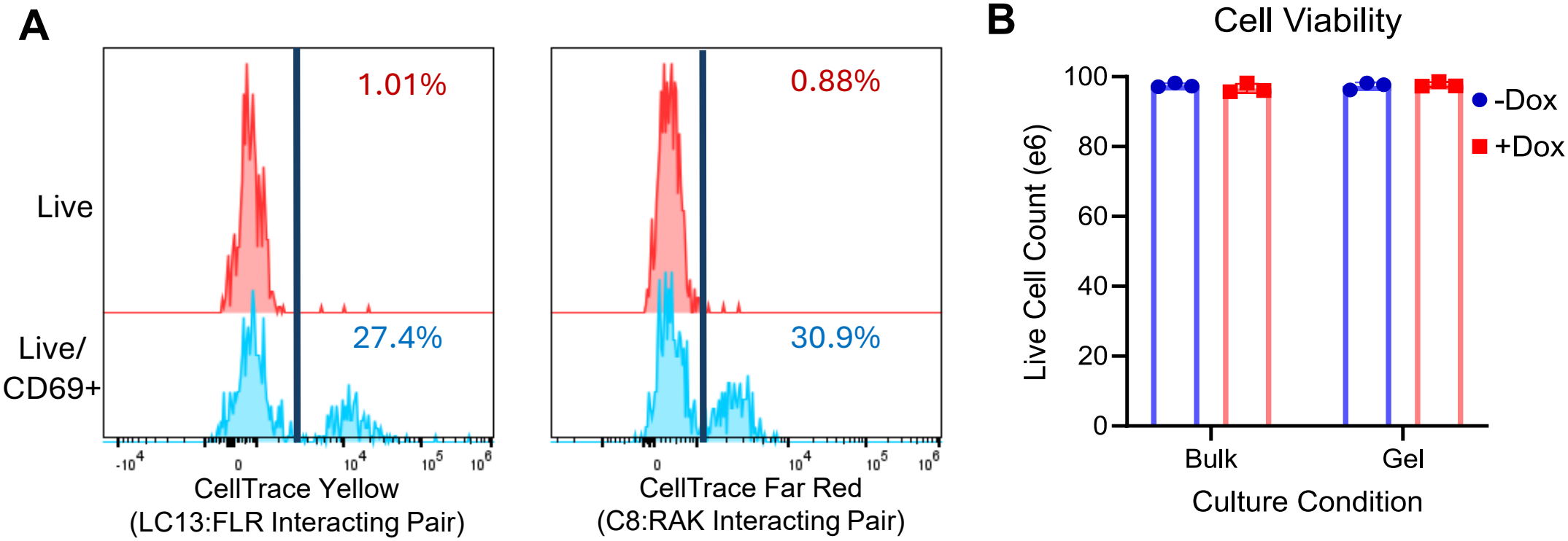
Gel encapsulation enables selective enrichment of matched pairs from a 2×2 synthetic library. **(A)** Representative flow cytometry histograms revealed higher CellTrace+ fractions in the CD69+ activated gate compared to the overall live cell gate for activating TCR:pMHC cells in the 2×2 TCR:pMHC library, which include both the LC13-FLR and C8-RAK matched activating pairs. These activation values correspond to the graph shown in **Fig 1F**. **(B)** Viability of cells in bulk vs gel culture +/- 1 μg/mL doxycycline after 48 hours. Experiments were performed in triplicate (n=3 distinct samples).

**Figure S5.**
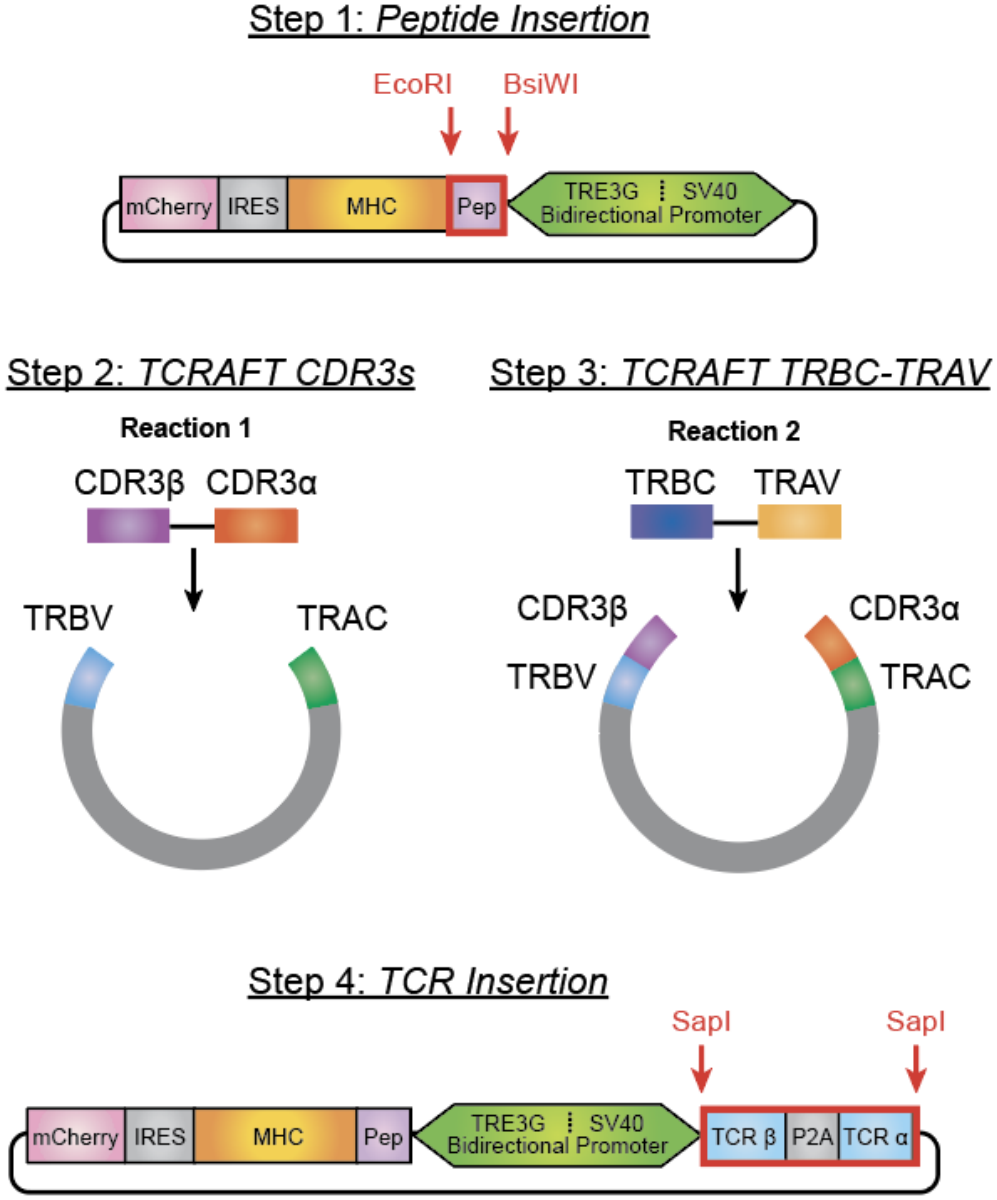
Pipeline for cloning into a custom TCR:pMHC plasmid vector, fully compatible with TCRAFT, to support efficient TCR:pMHC combinatorial library production.

**Figure S6.**
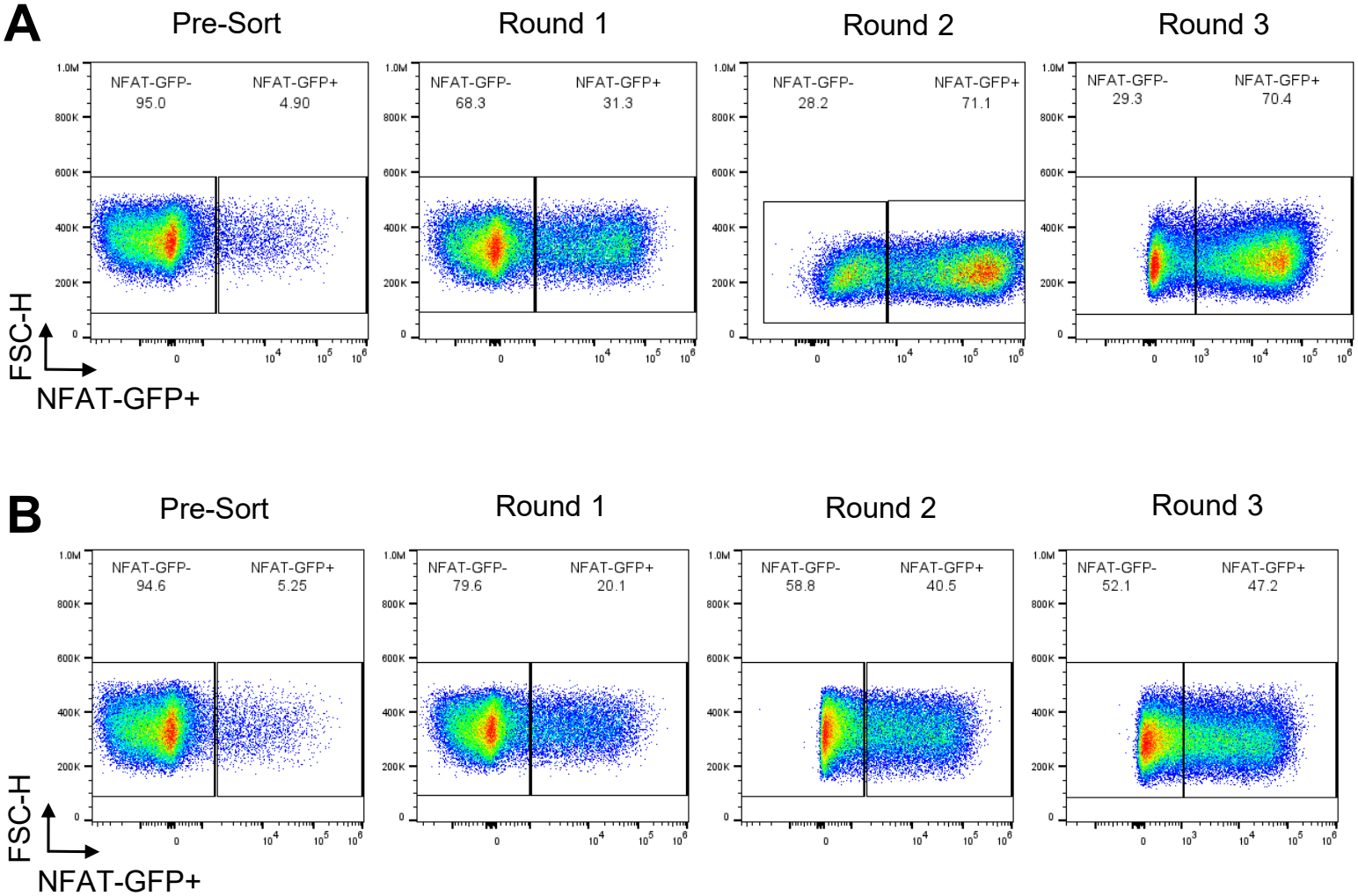
Analysis of RePLiCA libraries after hydrogel culture demonstrates that multiple rounds of sorting successfully enriches for cells from the library with an activating TCR:pMHC phenotype. **(A)** Representative flow cytometry plots tracking the % NFAT-GFP+ cells in the HIV-1 library over three rounds of sorting. Values correspond to the graphical display in Fig. 2B. **(B)** Representative flow cytometry plots tracking the % NFAT-GFP+ cells in the T1D library over three rounds of sorting. Values correspond to the graphical display in Fig. 2G.

**Figure S7.**
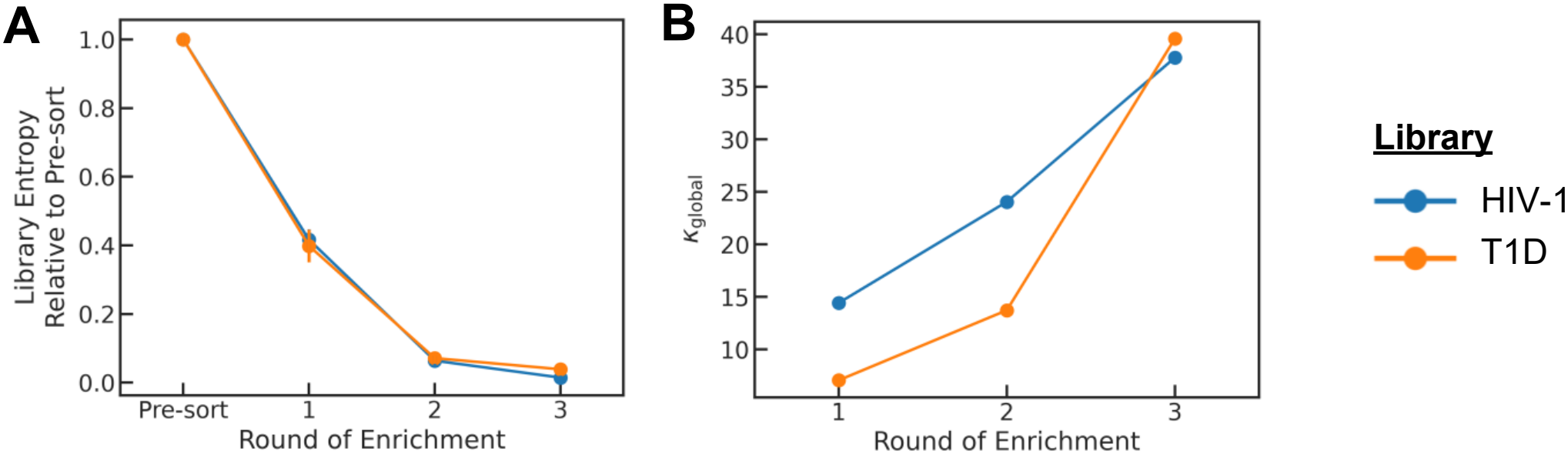
Library diversity and replicate convergence metrics. **(A)** Effective library sequence diversity (entropy) across rounds, relative to the Pre-Sort libraries. All replicates were subsampled 20 times to the same effective GFP+ count to account for differences in sequencing depths, and for each replicate the 20 subsamples were averaged to a mean value for that replicate. Mean ± standard deviation is shown across n=3 replicates. **(B)** The *κ*_global_ parameter over successive rounds of enrichment, estimated from well-measured pairs. A higher kappa indicates lower non-binomial variance.

## Supplementary Tables

**Table S1.**
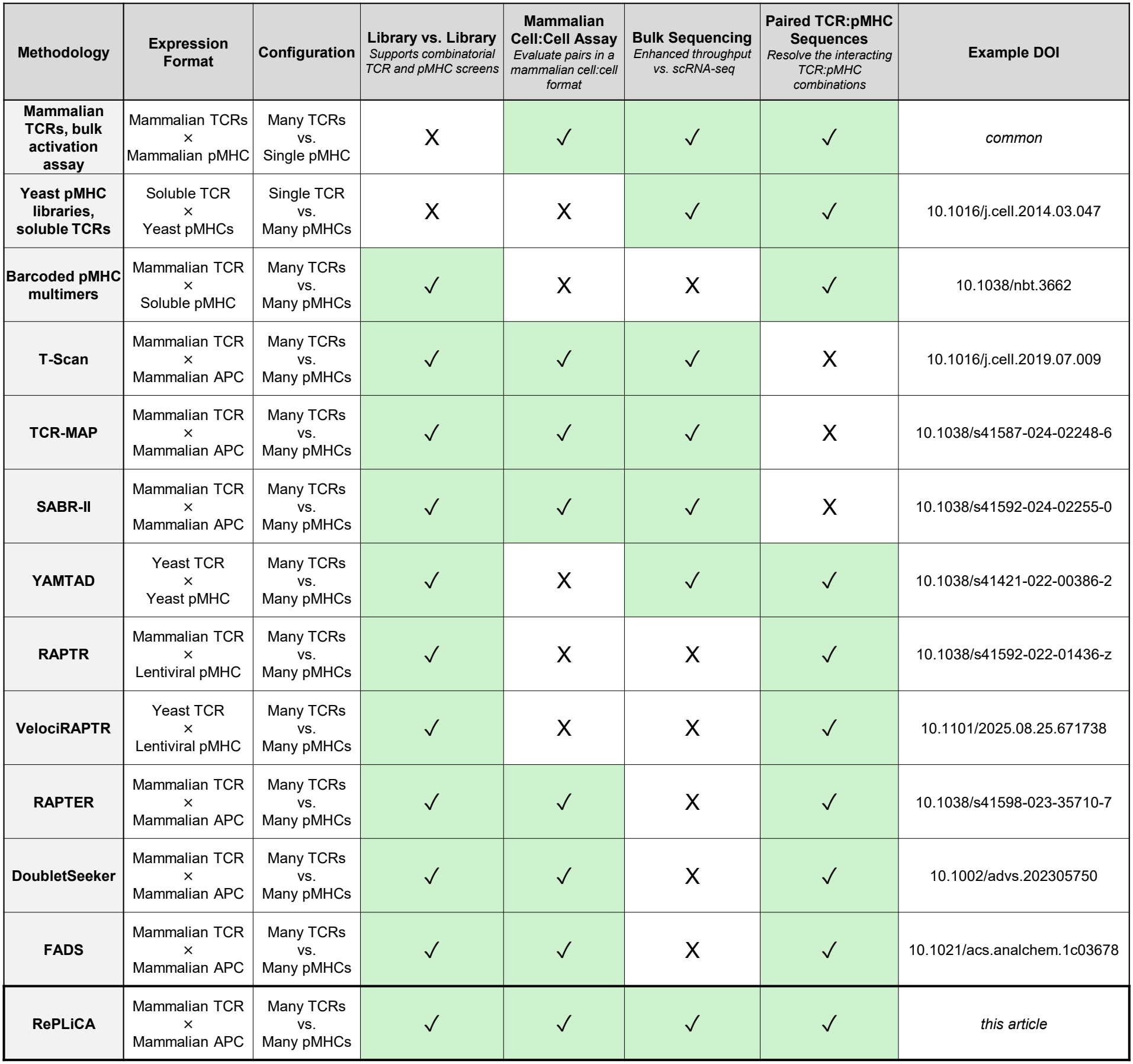
Overview of library-based TCR and pMHC interaction screening methods.

| **Methodology** | **Expression Format** | **Configuration** | **Library vs. Library**<br>*Supports combinatorial TCR and pMHC screens* | **Mammalian Cell:Cell Assay**<br>*Evaluate pairs in a mammalian cell:cell format* | **Bulk Sequencing**<br>*Enhanced throughput vs. scRNA-seq* | **Paired TCR:pMHC Sequences**<br>*Resolve the interacting TCR:pMHC combinations* | **Example DOI** |
|---|---|---|---|---|---|---|---|
| **Mammalian TCRs, bulk activation assay** | Mammalian TCRs<br>×<br>Mammalian pMHC | Many TCRs<br>vs.<br>Single pMHC | X | ✓ | ✓ | ✓ | *common* |
| **Yeast pMHC libraries, soluble TCRs** | Soluble TCR<br>×<br>Yeast pMHCs | Single TCR<br>vs.<br>Many pMHCs | X | X | ✓ | ✓ | 10.1016/j.cell.2014.03.047 |
| **Barcoded pMHC multimers** | Mammalian TCR<br>×<br>Soluble pMHC | Many TCRs<br>vs.<br>Many pMHCs | ✓ | X | X | ✓ | 10.1038/nbt.3662 |
| **T-Scan** | Mammalian TCR<br>×<br>Mammalian APC | Many TCRs<br>vs.<br>Many pMHCs | ✓ | ✓ | ✓ | X | 10.1016/j.cell.2019.07.009 |
| **TCR-MAP** | Mammalian TCR<br>×<br>Mammalian APC | Many TCRs<br>vs.<br>Many pMHCs | ✓ | ✓ | ✓ | X | 10.1038/s41587-024-02248-6 |
| **SABR-II** | Mammalian TCR<br>×<br>Mammalian APC | Many TCRs<br>vs.<br>Many pMHCs | ✓ | ✓ | ✓ | X | 10.1038/s41592-024-02255-0 |
| **YAMTAD** | Yeast TCR<br>×<br>Yeast pMHC | Many TCRs<br>vs.<br>Many pMHCs | ✓ | X | ✓ | ✓ | 10.1038/s41421-022-00386-2 |
| **RAPTR** | Mammalian TCR<br>×<br>Lentiviral pMHC | Many TCRs<br>vs.<br>Many pMHCs | ✓ | X | X | ✓ | 10.1038/s41592-022-01436-z |
| **VelociRAPTR** | Yeast TCR<br>×<br>Lentiviral pMHC | Many TCRs<br>vs.<br>Many pMHCs | ✓ | X | X | ✓ | 10.1101/2025.08.25.671738 |
| **RAPTER** | Mammalian TCR<br>×<br>Mammalian APC | Many TCRs<br>vs.<br>Many pMHCs | ✓ | ✓ | X | ✓ | 10.1038/s41598-023-35710-7 |
| **DoubletSeeker** | Mammalian TCR<br>×<br>Mammalian APC | Many TCRs<br>vs.<br>Many pMHCs | ✓ | ✓ | X | ✓ | 10.1002/advs.202305750 |
| **FADS** | Mammalian TCR<br>×<br>Mammalian APC | Many TCRs<br>vs.<br>Many pMHCs | ✓ | ✓ | X | ✓ | 10.1021/acs.analchem.1c03678 |
| **RePLiCA** | Mammalian TCR<br>×<br>Mammalian APC | Many TCRs<br>vs.<br>Many pMHCs | ✓ | ✓ | ✓ | ✓ | *this article* |

**Table S2.** HIV-1 and T1D estimated library sizes, transduction cell counts, and library coverage.

| **Library** | **Theoretical library size<br>(# TCRs × # pMHCs)** | **Cells Seeded for Transduction** | **Actual % of Cells Transduced** | **Transduced Cells at Actual MOI** | **Transduction Coverage** | **mCherry+ Cells Sorted** |
|---|---|---|---|---|---|---|
| **HIV-1** | 3,500 | 5,250,000 | 1.49 | 78,225 | 22 | 273,462 |
| **T1D** | 7,614 | 11,421,000 | 1.28 | 146,189 | 19 | 626,898 |

**Table S3.** HIV-1 and T1D library seeding and sorted cell counts in each round of NFAT-GFP sorting.

| **Library** | **Replicate** | **Cells seeded into gels** |  |  | **Sorted cells per round (GFP+ / GFP−)** |  |  |  |  |  |
|  |  | **Round 1** | **Round 2** | **Round 3** | **Round 1** |  | **Round 2** |  | **Round 3** |  |
|  |  |  |  |  | **GFP+** | **GFP−** | **GFP+** | **GFP−** | **GFP+** | **GFP−** |
|---|---|---|---|---|---|---|---|---|---|---|
| **HIV-1** | Gel #1 | 2.0E+06 | 2.0E+06 | 2.0E+06 | 49,584 | 390,943 | 424,368 | 1,110,395 | 730,141 | 332,306 |
|  | Gel #2 |  |  |  | 37,166 | 317,883 | 515,396 | 1,237,201 | 670,742 | 308,243 |
|  | Gel #3 |  |  |  | 44,313 | 362,526 | 422,731 | 1,035,154 | 664,864 | 311,243 |
| **T1D** | Gel #1 | 2.0E+06 | 2.0E+06 | 2.0E+06 | 38,001 | 345,050 | 339,446 | 1,307,526 | 528,608 | 707,394 |
|  | Gel #2 |  |  |  | 27,631 | 311,766 | 316,003 | 1,389,433 | 466,169 | 583,615 |
|  | Gel #3 |  |  |  | 25,587 | 207,922 | 288,520 | 1,413,240 | 330,209 | 412,145 |

## References

1. Raskov, H., Orhan, A., Christensen, J. P. & Gögenur, I. Cytotoxic CD8+ T cells in cancer and cancer immunotherapy. Br J Cancer 124, 359–367 (2021).

2. Arstila, T. P. et al. A direct estimate of the human alphabeta T cell receptor diversity. Science 286, 958–961 (1999).

3. Sewell, A. K. Why must T cells be cross-reactive? Nat Rev Immunol 12, 669–677 (2012).

4. Singh, N. Approval of the first TCR-based cell therapy. Mol Ther 32, 3195 (2024).

5. Li, J. et al. Clinical advances and challenges associated with TCR-T cell therapy for cancer treatment. Front Immunol 15, 1487782 (2024).

6. Sun, X. et al. Longitudinal analysis reveals age-related changes in the T cell receptor repertoire of human T cell subsets. J Clin Invest 132, (2022).

7. Rock, K. L., Reits, E. & Neefjes, J. Present Yourself! By MHC Class I and MHC Class II Molecules. Trends Immunol 37, 724–737 (2016).

8. Liu, B., Chen, W., Evavold, B. D. & Zhu, C. Accumulation of Dynamic Catch Bonds between TCR and Agonist Peptide-MHC Triggers T Cell Signaling. Cell 157, 357–368 (2014).

9. Sibener, L. V. et al. Isolation of a Structural Mechanism for Uncoupling T Cell Receptor Signaling from Peptide-MHC Binding. Cell 174, 672–687.e27 (2018).

10. Nauerth, M. et al. Flow cytometry-based TCR-ligand Koff-rate assay for fast avidity screening of even very small antigen-specific T cell populations ex vivo. Cytometry Part A 89, 816–825 (2016).

11. Huisman, B. D., Balivada, P. A. & Birnbaum, M. E. Yeast display platform with expression of linear peptide epitopes for high-throughput assessment of peptide-MHC-II binding. Journal of Biological Chemistry 299, 102913 (2023).

12. Peng, S. et al. Sensitive Detection and Analysis of Neoantigen-Specific T Cell Populations from Tumors and Blood. Cell Rep 28, 2728–2738.e7 (2019).

13. Fahad, A. S. et al. Immortalization and functional screening of natively paired human T cell receptor repertoires. Protein Eng Des Sel 35, gzab034 (2022).

14. Kula, T. et al. T-Scan: A Genome-wide Method for the Systematic Discovery of T Cell Epitopes. Cell 178, 1016–1028.e13 (2019).

15. Kohlgruber, A. C. et al. High-throughput discovery of MHC class I-and II-restricted T cell epitopes using synthetic cellular circuits. Nat Biotechnol 43, 623–634 (2025).

16. Afeyan, A. B., Wu, C. J. & Oliveira, G. Rapid parallel reconstruction and specificity screening of hundreds of T cell receptors. Nat Protoc 20, 539–586 (2025).

17. Bentzen, A. K. et al. Large-scale detection of antigen-specific T cells using peptide-MHC-I multimers labeled with DNA barcodes. Nat Biotechnol 34, 1037–1045 (2016).

18. Wang, L. & Lan, X. Rapid screening of TCR-pMHC interactions by the YAMTAD system. Cell Discov 8, 30 (2022).

19. Dobson, C. S. et al. Antigen identification and high-throughput interaction mapping by reprogramming viral entry. Nat Methods 19, 449–460 (2022).

20. Gaglione, S. A. et al. Scalable TCR synthesis and screening enable antigen reactivity mapping in vitiligo. Immunity S1074761326000014 (2026) doi:10.1016/j.immuni.2026.01.001.

21. Wang, S. et al. High-throughput and multimodal profiling of antigen-specific T cells with a droplet-based cell-cell interaction screening platform. Biosensors and Bioelectronics 267, 116815 (2025).

22. Argaet, V. P. et al. Dominant selection of an invariant T cell antigen receptor in response to persistent infection by Epstein-Barr virus. J Exp Med 180, 2335–2340 (1994).

23. Luppov, D. V. et al. VDJdb in 2026: boosting T-cell receptor recognition evidence using paratope embeddings and AI-based structure prediction. Nucleic Acids Research gkag904 (2026) doi:10.1093/nar/gkag904.

24. Varela-Rohena, A. et al. Control of HIV-1 immune escape by CD8 T cells expressing enhanced T-cell receptor. Nat Med 14, 1390–1395 (2008).

25. Cole, D. K. et al. Dual Molecular Mechanisms Govern Escape at Immunodominant HLA A2-Restricted HIV Epitope. Front. Immunol. 8, 1503 (2017).

26. Rosenberg, A. M., Ayres, C. M., Medina-Cucurella, A. V., Whitehead, T. A. & Baker, B. M. Enhanced T cell receptor specificity through framework engineering. Front. Immunol. 15, 1345368 (2024).

27. Bulek, A. M. et al. Structural basis for the killing of human beta cells by CD8+ T cells in type 1 diabetes. Nat Immunol 13, 283–289 (2012).

28. Cole, D. K. et al. Hotspot autoimmune T cell receptor binding underlies pathogen and insulin peptide cross-reactivity. Journal of Clinical Investigation 126, 2191–2204 (2016).

29. Banerjee, A. et al. T cell receptor cross-reactivity prediction improved by a comprehensive mutational scan database. Cell Systems 16, 101345 (2025).

30. Skowera, A. et al. CTLs are targeted to kill β cells in patients with type 1 diabetes through recognition of a glucose-regulated preproinsulin epitope. J. Clin. Invest. JCI35449 (2008) doi:10.1172/JCI35449.

31. Knight, R. R. et al. Human β-Cell Killing by Autoreactive Preproinsulin-Specific CD8 T Cells Is Predominantly Granule-Mediated With the Potency Dependent Upon T-Cell Receptor Avidity. Diabetes 62, 205–213 (2013).

32. Messemaker, M. et al. A functionally validated TCR-pMHC database for TCR specificity model development. Preprint at 10.1101/2025.04.28.651095 (2025).

33. Fahad, A. S. et al. Immortalization and functional screening of natively paired human T cell receptor repertoires. *Protein Engineering*, Design and Selection 35, gzab034 (2022).

34. Fahad, A. S. et al. Cell activation-based screening of natively paired human T cell receptor repertoires. Sci Rep 13, 8011 (2023).

35. De Coster, W. & Rademakers, R. NanoPack2: population-scale evaluation of long-read sequencing data. Bioinformatics 39, btad311 (2023).

36. Dhanda, S. K. et al. Development of a novel clustering tool for linear peptide sequences. Immunology 155, 331–345 (2018).

